# Laboratory protocol for the rearing of *Megachile sculpturalis* Smith, 1853 (Hymenoptera), an invasive solitary bee species

**DOI:** 10.64898/2026.12.10.772820

**Authors:** Witter Julia, Fuchs Roman, Dötterl Stefan, Lanner Julia

## Abstract

To better understand aspects of bee biology that are difficult to study under natural conditions, such as factors influencing dev4895elopment, laboratory experiments are required. These experiments allow specific parameters to be controlled and others to be deliberately manipulated. Here, we introduce a laboratory rearing method for cavity-nesting bees that overwinter as prepupa. We developed our protocol using *Megachile sculpturalis* Smith, 1853, an Asian bee, that has become invasive to the United States and Europe. Over the last years, it has become an increasingly popular model organism in the field of invasion biology, which, depending on the study design, requires laboratory reared specimens.

We were able to successfully rear *M. sculpturalis* under laboratory conditions with survival rates of 79 and 88 %. We evaluated the survival rate, the duration of developmental stages and sex ratio of laboratory-raised bees of two consecutive years and tested for the dependency of the duration of developmental stages on sex and year of rearing. To determine whether our rearing conditions produce similarly sized individuals to those hatching under natural conditions, we compared the intertegular distances (ITD) between our laboratory reared bees with those from the same population that hatched in an outside flight cage. We found an influence of sex on the duration of developmental stages, and varying durations of developmental stages in males between the two years. The ITDs between laboratory and flight cage bees did not differ. Overall, our protocol proved suitable for rearing of *M. sculpturalis* enables physiological, ecological or genetic studies.

## 1. Introduction

Bees are important and highly diverse pollinators of wild and crop plants that contribute largely to ecosystem functioning and agricultural yields, making them a subject of considerable research interest (e.g. Patel et al., 2021; Tepedino, 1979). However, not all research questions, especially those concerning early development, can be addressed in field studies due to the variability of environmental conditions, such as temperature and humidity. Rearing bees under laboratory conditions allows for the control of these conditions and the manipulation of selected variables (e.g. Radmacher & Strohm, 2011). This makes it possible to conduct studies that require direct manipulation of the study organism, such as studies on physiological processes during development or nutritional requirements for development (MacIvor, 2017; Wang et al., 2016), the influence of pesticides or parasites on development (Fauser-Misslin et al., 2014; Otti & Schmid-Hempel, 2007), the influence of larval diet on foraging behaviour of the adult bee (Praz et al., 2008), and the development of treatments to fight against bee diseases (Koch & Schmid-Hempel, 2011).

To enable these laboratory studies, rearing conditions need to be adjusted to the developmental needs of the studied bee, which can be just as diverse as the lifestyles of bees in general. For example, there is considerable variation in terms of the total duration of development, the duration of the dormant stage and voltinism, which are controlled by environmental conditions, such as cold and warm periods, as well as humidity (e.g. Michener, 2007; Westrich, 2019). These factors must be considered for successful laboratory rearing to achieve an appropriate hatching rate. So far, rearing protocols have mainly focused on hive-nesting, eusocial species, such as *Apis mellifera*, L., 1758 (Büchler et al., 2025; Schmehl et al., 2016; Silva et al., 2009) and *Bombus terrestris*, L., 1758 (Kato et al., 2022; Přidal & Hofbauer, 1996). Some rearing protocols are also available for above-ground-nesting mason bees (e.g. *Osmia lignaria,* Say, 1837 (Williams et al., 2024); *O. bicornis*, Linnaeus, 1758 (Becker & Keller, 2016, Splitt et al., 2022); *O. caerulescens,* Linnaeus, 1758 (Becker & Keller, 2016)). All these bees either overwinter as mated females or imago. However, to the best of our knowledge, no protocol has yet been proposed that provides direct access to bees that overwinter in the prepupa stage, such as *Megachile sculpturalis* Smith, 1853.

*Megachile sculpturalis* is a solitary bee native to East-Asia, that has been accidentally introduced to North America (Mangum & Brooks, 1997) and Europe (Vereecken & Barbier, 2009). It is the first and only bee species documented on the European continent that is considered invasive (IUCN, 2019) due to its competitive behaviour against native cavity-nesting bees, and its continuous rapid spread outside its native range of distribution (Geslin et al., 2020; Lanner et al., 2020a; Straffon-Díaz et al., 2021). The females of this bee species build their nests in pre-existing cavities, mainly of wooden material (e.g. reeds, cartilage, wooden stems etc.; Fornoff et al., 2024; Pizzini et al., 2025), requiring an inner diameter of at least 7-8 mm (Lanner et al., 2020a; Mangum & Brooks, 1997). Brood cells are commonly constructed from resin, though females present opportunistic behaviour patterns in terms of nest construction and were also observed to use artificial materials, such as plastic (Fornoff et al., 2024). The number of cells per nest varies between one and 16, usually with an additional chamber without brood before the first brood cell as a protection against parasites, the so-called antechamber (Bogo et al., 2024; Fornoff et al., 2024). *Megachile sculpturalis* exhibits significant variation in body size within and between sexes and has a female to male sex-ratio of 1:3 (Fornoff et al., 2024) or 1:4 (Straffon-Díaz et al., 2021) under natural conditions, with males hatching approximately 6-14 days earlier than females (Bogo et al., 2024; Fornoff et al., 2024; Kakutani et al., 1990).

In recent years, *M. sculpturalis* has been increasingly used as a model organism for research on invasive pollinators when it comes to e.g., population genetics (Lanner et al., 2021) as well as dispersal and spread (e.g. Amiet, 2012; Dubaić & Lanner, 2021; Lanner et al., 2020a; Quaranta et al., 2014). Further, yet unexplored fields of research, such as disease vector ecology, include experiments, for example on the behaviour, development, physiology, or health of this species, which could be conducted season-independently with direct access to the individual developmental stages. Here, we present a lab-based rearing protocol for *M. sculpturalis* and validate its applicability in comparing bee individuals reared in the laboratory with individuals of the same population hatching from their nests in an outside flight cage. Specifically, for two consecutive years we (1) evaluated the survival rate of laboratory-reared individuals, (2) documented the duration of the developmental stages and tested for potential sex and year differences of development, and (3) compared the body size (intertegular distance, ITD; Cane, 1987) between laboratory-reared and naturally hatching males.

## 2. Materials & Methods

### 2.1. Experimental design

This protocol was developed using bees obtained from trap nests (*Arundo donax* reeds) provided by a citizen scientist. A random subset of the nests was used to harvest developing bees (206 developing bees of *M. sculpturalis*, thereof 161 prepupae and 45 pupae from 123 nests) in March and May 2025 as well as in April 2026, whereas the other subset was used as a control group developing in an outside flight cage.

Using Plant Growth Chambers, the harvested, developing bees were exposed to temperature and humidity conditions that mimic the conditions approximately six weeks prior to the start of the flight period of this bee species in Austria (beeradar.info). Materials used in this protocol can be found in **Table 1**. The duration of each developmental stage and sex per individual was recorded. In both lab-raised bees and bees of the control group, the sex ratio was more strongly male-biased than the ratio reported in the literature (1:3; Fornoff et al., 2024; Maeta et al., 2008). In 2025, a single female hatched along 81 males in the laboratory, and only males hatched in the control group in the flight cage. After adjusting the reeds for larger diameters, in 2026, a sex ratio of 1:7 females to males was observed. This discrepancy may be due to environmental conditions influencing the probability of sex allocation in nest-founding females as shown by Wittmann et al. (2025), that favoured the production of females in our test group. Alternatively, small reed diameters may have favoured the production of males over the larger females (Seidelmann et al., 2016). Anyhow, as the sex of the bee is determined during the egg laying by a female, it is not affected by our protocol.

**Table 1:** Material list for rearing and keeping Megachile sculpturalis in the laboratory.

| **Extraction of prepupae (see preliminary steps)** |
|---|
| Bee nests (e.g. bamboo or giant reed trap nests) |
| Wooden cutting board |
| Chisels |
| Forceps |
| **Rearing prepupae** |
| Plant Growth Chambers (e.g., SE41-AR2CLT, series 30113.03.21, Percival Scientific Inc., USA and MLR-350T, series 60704345, SANYO Electric Co., Ltd., Japan) |
| Sterile 6-well Nunc Cell- Culture Treated Multidish (Catalog no. 140675; Ø6 cm, 1cm deep; Thermo Fisher Scientific, Denmark) |
| Paper towel |
| Digital-Thermo-/Hygrometer (e.g., HY-10-TH, VOLTCRAFT®, Germany) |
| Plastic tray filled with water (e.g., 34 cm x 18 cm x 6 cm) |
| **Keeping adult bees** |
| 2 insect boxes (25 cm x 15 cm x 20 cm) |
| Aluminium foil |
| Paper towel |
| Petri dishes (Ø 9 cm) |
| Sponges (Ø 6 cm, e.g. CRASPIRE GmbH, Germany) |
| 50 mL Falcon tubes |
| Sugar solution (20%) made from household sugar/ fresh inflorescences kept in water-filled 1.5 mL Eppendorf tubes |

#### 2.1.1 Preliminary steps

1. Obtain trap nests from private or commercial breeders, from which the *M*. *sculpturalis* nests can then be selectively extracted. The species is recognizable by its resin plug at the entrance and the dependency on large diameters of the cavities. We recommend using trap nests (e.g. *Arundo donax,* see **Fig. 1A**), which are commonly used as artificial nesting structures in private gardens. Natural nesting sources of *M*. *sculpturalis*, such as tree trunks, are difficult to find and the cells are hard to access. Ensure that the bees have reached the prepupal developmental stage and stayed long enough in diapause (typically during autumn and early winter after egg-laying for temperate-zone insects) to re-initiate development after the winter solstice (Yocum et al., 2005).
2. Extract the prepupae, by carefully opening each nest on a hard surface (e.g. a wooden cutting board), inserting chisels at one end and splitting it along the grain. Subsequently, the resin brood cells are carefully opened with forceps or hands. If not already ripped in the process, the cocoon enclosing the individual prepupa is opened with two pairs of forceps.

#### 2.1.2. Protocol

##### Temperature and humidity conditions in Plant Growth Chambers

The Plant Growth Chambers (SE41-AR2CLT, series 30113.03.21, Percival Scientific Inc., USA and MLR-350T, series 60704345, SANYO Electric Co., Ltd., Japan) were set to 25°C for 16 hours (“day”) and 20°C for eight hours (“night”). The temperature regime replicated the average environmental conditions experienced by this summer species in Austria, four to six weeks prior to their natural hatching time, i.e. at the beginning of July. As our Plant Growth Chambers did not have automated humidity control, two shallow plastic trays filled with water were placed in the upper and lower sections of the chambers (see **Fig. 1C**). For the following six weeks, temperature and humidity were checked daily using a digital Thermo-/Hygrometer (HY-10-TH, VOLTCRAFT®, Germany). If necessary, water was added to maintain a humidity level of 60–70%. Developing bees were kept in darkness, whereas adult bees were exposed to a cycle of 16h light and 8h darkness.

**Figure 1:**
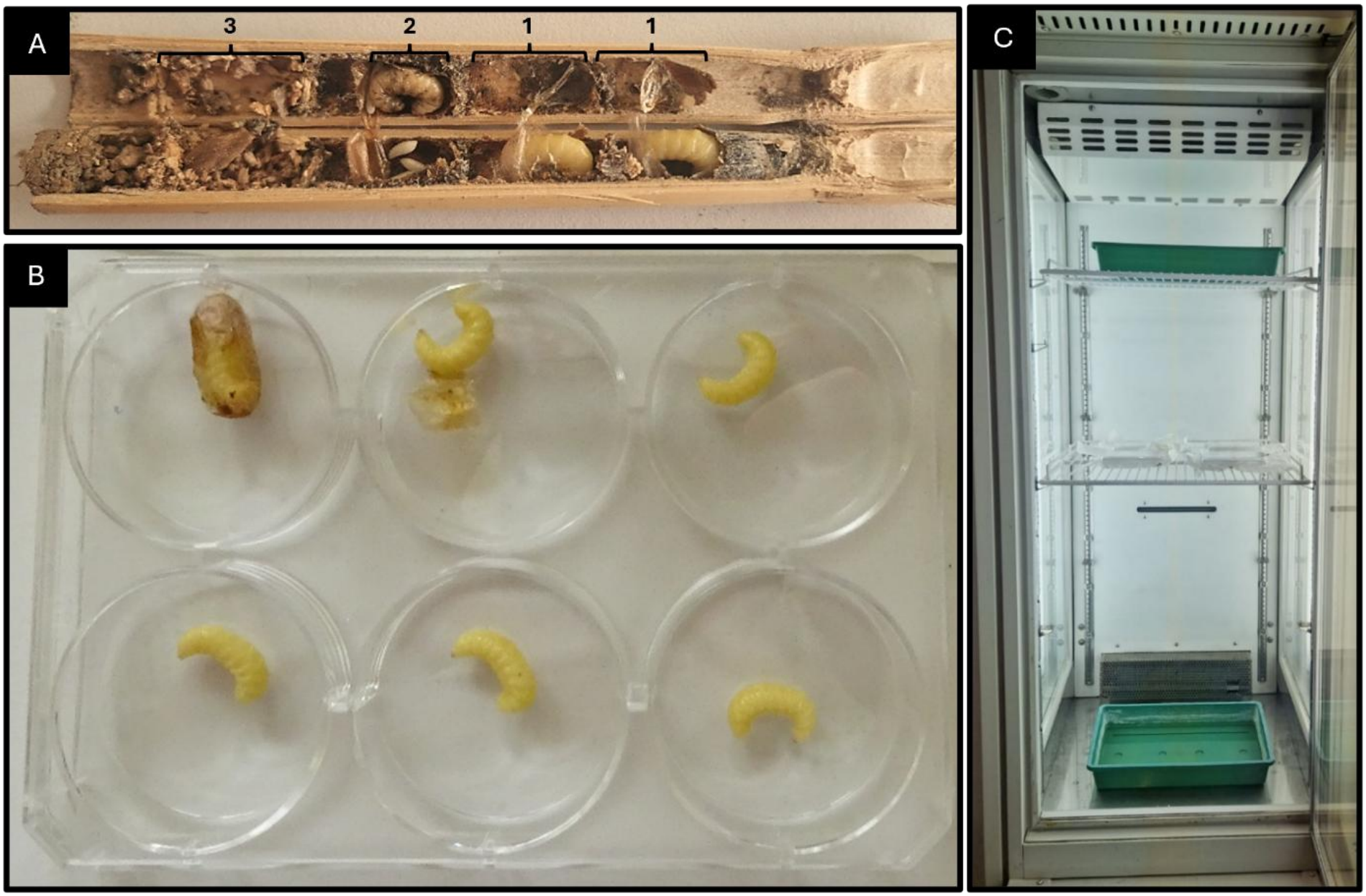
Transfer of prepupa from the nest into the climate chamber. (**A**) Nest with prepupa of *Megachile sculpturalis* (1), a parasitized cell (2) and an antechamber (3). (**B**) Prepupae transferred into a 6-well Nunc Cell-Culture Treated Multidish. (**C**) Climate chamber with two water filled plastic trays to ensure constant humidity and the multidish, with the bee-containing multidish placed in the middle section.

##### Keeping developing bees and developmental monitoring

Using forceps, each prepupa was placed into a separate, individually labelled, 6-well Nunc Cell-Culture Treated Multidish (Catalog no. 140675; Ø 6 cm, 1cm deep; Thermo Fisher Scientific, Denmark, see **Fig. 1B**), with a clean and dry paper towel on top, to allow air circulation. The lid was then put on loosely and the Multidish containing the prepupae was placed in the middle section of the chamber (MLR-350T, series 60704345, SANYO Electric Co., Ltd., Japan). For the following six weeks, all dishes placed into the chamber were checked daily, to monitor the bees´ developmental progress (i.e. unsclerotized pupa, sclerotizing pupa, fully sclerotized pupa), and to remove any individuals that were not developing. In addition, the paper towels were changed weekly to prevent mould. After fully developing into adults, the bees were sexed and post-matured for three to five days, before they turned onto their feet and started moving.

##### Keeping adult bees under laboratory conditions

Adult bees were divided by sex and transferred into insect boxes lined with clean paper towels. Each box was covered with aluminium foil before the lid was put on to prevent desiccation. The insect boxes were then transferred to a second Plant Growth Chamber (SE41-AR2CLT, series 30113.03.21, Percival Scientific Inc., USA), set to the same temperature scheme, but offering light during the day. The bees were provided with sponges soaked in a 20 % sugar solution made from household sugar, which were offered in petri dishes. Supervision was required to ensure that the bees accept the feeder. Ideally, they should be placed on the feeders several times. To prevent mould and to ensure an adequate food supply, the paper towels were replaced and the sponges washed daily. If available, bees were alternatively fed by inflorescences of plants (e.g. *Viburnum rhytidophyllum, V. carlcephalum, Wisteria sinensis, Ligustrum vulgare, Lavandula angustifolia, Buddleja davidii*) kept in water-filled 1.5 mL Eppendorf vials, that were also replaced daily. After one to two days the water trays were removed from the chamber, as flowers and sponges provided enough humidity in the aluminium-covered insect containers.

### 2.2 Protocol validation

#### 2.2.1 Measuring ITDs

The intertegular distance (ITD) was measured using a digital calliper (41 2811 100, HOLEX®, Germany) under a binocular microscope (SWH10X, KERN® Optics, Germany). Twenty individuals per treatment (laboratory vs. flight cage reared) stored in 80% ethanol were measured, except for the laboratory-raised bees from 2026, where only 15 individuals were available. We exclusively measured males, as in 2025 only one female hatched.

#### 2.2.2 Statistical analyses

Statistical analyses were performed using R, version 4.5.1.

We defined the survival rate as the number of harvested bees that successfully developed from prepupal or pupal stage to adulthood relative to the initial number of developing bees. We compared the extraction-related and natural mortality for harvested prepupa among the two study years using a Fisher’s Exact test embedded in the core package of R. Individuals harvested as pupa were excluded from the analysis as pupa were only harvested in 2025. We categorized the consecutive developmental stages of the species for statistical testing as the following: the period from when the bees shed their prepupal moult and turned into pupae to when they started to sclerotize, was defined as “Unsclerotized pupa”; the period between the start of sclerotization and the fully sclerotized bee was denominated as “Sclerotising pupa”; the period between the bee becoming fully sclerotized and the hatching of the adult was called “Fully sclerotized bee”.

To investigate whether the pattern of duration of the three developmental stages differed between the two years and sexes, a three-way mixed-design repeated measures ANOVA was performed. Two different models were calculated. To test for the effect of sex on the duration of the developmental stages, we only used data from 2026, as the dataset from 2025 contained only a single female. The three developmental stages were included as a within-subject factor, while sex (two levels) was included as between-subject factor. A significant interaction between the within-subject factor and sex would indicate significant differences in the duration of the developmental stages between the sexes. For the second model, testing for the effect of the year on the duration of the developmental stages, we included data of males from both years. Developmental stages were included as a within-subject factor, while year (two levels) was included as between-subject factor. A significant interaction between the within-subject factor and year would indicate significant differences in the duration of the developmental stages between the years. For both models the individual identity was included as the subject identifier to account for repeated measurements of the three developmental stages within the same individual. Only individuals with data points for all three developmental stages were included into the analysis (N = 101). Sphericity was assessed using Mauchly’s test, and Greenhouse-Geisser corrections were applied where necessary. Statistical analyses were performed using the R package *afex*.

Effects of year and rearing location on ITD were assessed calculating a GLM embedded in the core package, with year and rearing location as fixed factors.

## 3. Results

From the initial 206 individuals, 17 (8.3 %) bees were killed during extraction from the reeds due to handling mistakes. Another 16 (7.8 %) bees died during the rearing process. The extraction-related mortality was similar in both years (8.7 % in 2025 and 7.8 % in 2026), and so was the mortality of prepupa resulting from other causes (2025: 3.5 % and 2026: 2.0%; Fisher’s exact test: p-value = 0.622). Ultimately, 173 individuals (survival rate of 78.8 % in 2025 and 88.2 % in 2026; 2025: one female and 81 males, 2026: 11 females and 79 males) developed into adults and could be used for further statistical analysis. On average (pooled among years), males and females remained in the pupa stage for six days (females ± 4 days, males ± 3 days; mean ± SD) before the sclerotisation process began. To fully sclerotize, males took 13 ± 4 days and females 16 ± 3 days, followed by another 8 ± 2 and 11 ± 2 days for males and females, respectively, to hatch as adult. Therefore, males remained 27 ± 9 days in the pupa stage, whereas females took 33 ± 9 days. First, eyes and wings were sclerotized, followed by the abdomen (from the distal to the proximal parts of the tergites and sternites), and finally, the thorax and head (see pictures **Fig.2**).

**Figure 2:**
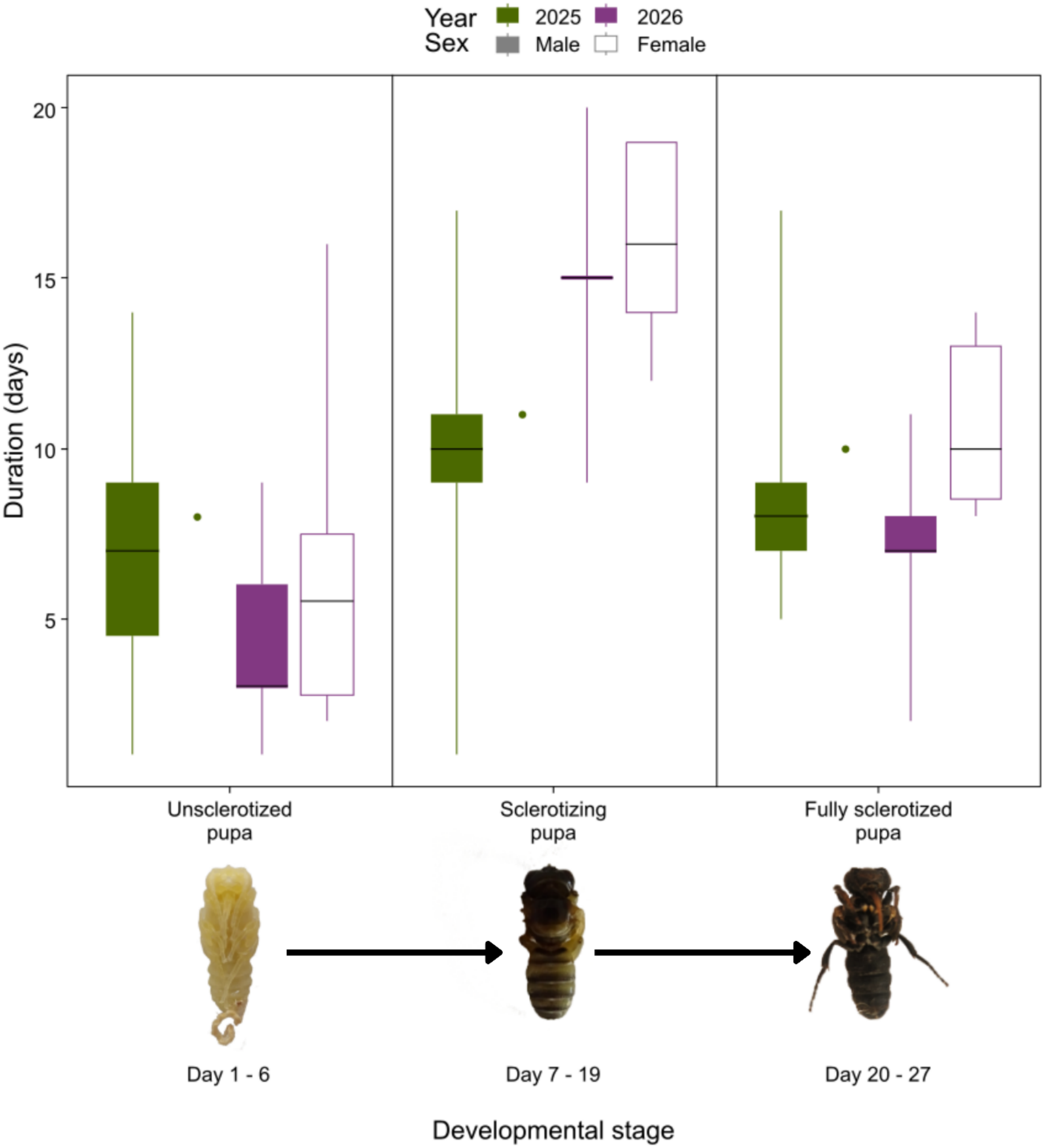
**(A)** The duration of the individual developmental stages (Unsclerotized pupa, Sclerotizing pupa and Fully sclerotized pupa) of laboratory-reared female and male *Megachile sculpturalis* in 2025 and 2026. Black horizontal lines indicate the mean number of days; boxes represent the first and third quartiles (25th and 75th percentiles), and whiskers indicate the minimum and maximum values. The single female from 2025 is indicated by a green dot. **(B)** Phases of development from a yellow pupa to hatching, showing the average number of days for *M. sculpturalis* males.

The statistical analysis of the dataset from 2026 with both sexes included showed that the duration of the different developmental stages differed between the sexes (within-subject factor x sex; ANOVA_sex_: F_1, 26_ = 92.70, p < 0.001, see also **Fig. 2A**). Posthoc two-sample tests revealed that this effect is due to a significantly longer duration of the sclerotizing pupa stage in females (p < 0.001 and **Fig. 2A**), with no differences in the other developmental stages (p > 0.50). When testing males only of both study years, we found a significant effect of the year of rearing on the duration of developmental stages (within-subject factor x year; ANOVA_year_: F_1, 91_= 122.21, p < 0.001). Posthoc two-sample tests revealed that this effect is due to a significantly longer duration of the unsclerotized pupa stage in the year 2025 (p = 0.007 and **Fig. 2A**) and a significantly shorter duration of the sclerotization stage in 2025 (p < 0.001 and **Fig. 2A**).

The intertegular distances of males (ITD) did not differ between the study years (lab-raised: 3.85 mm ± 0.22 in 2025, 3.55 mm ± 0.51 in 2026; flight-cage hatching: 3.75 mm ± 0.17 in 2025, 3.79 mm ± 0.33; GLM (year): df_1, 71_ = 3.04, p = 0.086), or rearing locations (GLM (rearing location): df_1, 71_ = 0.80, p = 0.376).

## 4. Discussion

Our protocol allows for the reliable rearing of *Megachile sculpturalis* bees in a laboratory setting, starting at the prepupal stage. Laboratory-reared bees were similar in size to those in a control group that hatched outside in a flight cage, and their mortality rate and developmental duration of both sexes were comparable to that reported for this species in natural populations (Bogo et al., 2024; Fornoff et al., 2024; Kakutani et al., 1990). Therefore, this method produces results similar to those observed in nature and is suitable for wider application in laboratory experiments.

At the level of individual developmental stages, our model for male bees revealed that the duration of the first two stages differed between 2025 and 2026. As the rearing conditions in the laboratory for both batches were kept identical, environmental conditions in the summers prior to hatching, when the nests were provisioned and the eggs were laid, could have led to different developmental durations. Besides environmental conditions, such as temperature, the quality and quantity of pollen are a prominent factor influencing early and later larval development (Bukovinszky et al., 2017; Filipiak et al., 2017; Vanderplanck et al., 2014). Thus, it is possible that the pollen composition provided by the female affected the duration of the developmental stages differently for both years.

Overall, our protocol provides a reliable basis for studying cavity-nesting solitary bees, that overwinter as prepupae. It can be applied and adapted for other solitary bee species by adjusting the temperature scheme.

## 5. Acknowledgments

We thank Marco De Martini Lucchini who supplied us with *M. sculpturalis* nests and for sharing his knowledge on this species. We also thank Monika Farina for the support of bringing the reeds to our laboratory.

## 6. Disclosure

### Author Contributions

**Julia Witter:** Writing –original draft, Methodology, Investigation, Formal Analysis, Visualization**. Roman Fuchs:** Methodology, Writing – review and editing**. Stefan Dötterl:** Funds acquisition, Methodology, Writing – review and editing, Formal Analysis, Supervision**. Julia Lanner:** Funds acquisition, Methodology, Writing – review and editing, Supervision.

